# Early life adversity durably disrupts lateralized neuroimmune organization of the mouse nodose ganglia

**DOI:** 10.64898/2026.12.20.775601

**Authors:** Sirajan Kamara, Meaghan McCoy, Pat Levitt, Anna Kamitakahara

**Affiliations:** Developmental Neuroscience and Neurogenetics Program, The Saban Research Institute, Children’s Hospital Los Angeles, Los Angeles, California, 90027, USA; Neuroscience Graduate Program, University of Southern California, Los Angeles, California, 90007, USA; Department of Pediatrics, Keck School of Medicine of University of Southern California, Los Angeles, California, 90033, USA

**Author notes:** Lead Contact and Corresponding Author: Anna Kamitakahara, PhD Assistant Professor of Research The Saban Research Institute Children’s Hospital Los Angeles Keck School of Medicine, University of Southern California 4661 Sunset Blvd MS135, Los Angeles CA 90027.

**Keywords:** Early Life Adversity, Stress, Vagus, Nodose Ganglion

## Abstract

Early-life adversity (ELA) has lasting consequences for health across the lifespan, effects that have been linked, in part, to blunted sympathetic responsiveness and reduced parasympathetic vagal tone. Whether ELA also alters vagal afferent neurons is largely unknown. Vagal sensory neurons, whose cell bodies reside in the nodose ganglion, provide the central nervous system with detailed interoceptive input about the internal state of the body used to respond adaptively to allostatic disturbances and maintain homeostatic balance. To determine whether ELA induces lasting molecular changes in these neurons, we used a limited-resources mouse model that produces an unpredictable, stressful environment from postnatal day (P) 2-9. We performed bulk RNA sequencing, multiplexed *in situ* hybridization, and immunohistochemistry on nodose ganglia collected in late adolescence (P50), several weeks after ELA exposure. In care-as-usual (CAU) control mice, gene expression and macrophage density differed markedly between the left and right nodose ganglia. This lateralization was diminished in ELA mice, with affected transcripts predominantly related to immune regulatory functions, including *Stat1*, *B2m*, *Gbp3*, *Ifit3*, *C4b*, and *Faim*. Within cytokine-responsive *Trpa1*+ neurons, ELA reduced expression of *Stat1*, *C4b*, and *Faim*. ELA was also associated with reduced macrophage density in the left nodose ganglion, resulting in diminished lateralization. Together, these findings indicate that ELA produces lasting alterations in the neuro-immune environment of the nodose ganglion, disrupting normal left–right asymmetry, and potentially altering vagal detection of immune signals.

## 1. Introduction

Exposure to multiple adverse childhood experiences (ACES), such as neglect, abuse, witnessing violence, home and community unpredictability, and caregiver mental health issues, increases the risk for physical and mental health conditions (Boyce et al., 2021; Felitti et al., 1998; Webster, 2022). These include disturbances of metabolic, immune, and neural systems (Birnie and Baram, 2025; Felitti et al., 1998; Rice et al., 2008; Walker et al., 2017; Webster, 2022). Understanding the biological pathways linking the toxic stress induced by early life adversity (ELA) to increased morbidity in adolescents and adults is an important step toward mitigating its effects.

ELA disrupts autonomic function, producing an imbalance between sympathetic and parasympathetic output to the body, which manifests as blunted sympathetic responsiveness to stressful stimuli and reduced heart rate variability (Brindle et al., 2022; Panvini et al., 2026; Rhoads et al., 2026; Young-Southward et al., 2020). Given these effects on both brain and body, the vagal circuits that link them have received surprisingly little attention compared with forebrain circuits. Emerging evidence indicates that ELA also alters interoceptive body-to-brain signaling carried by vagal and spinal afferents (Schaan et al., 2019). Interoceptive input from the cardiovascular, pulmonary, gastrointestinal, and immune systems is integrated centrally to modulate sympathetic and parasympathetic function and thus may contribute to the autonomic imbalance observed after ELA. Here we examine the impact of ELA on vagal sensory neurons that convey interoceptive information about the physiological state of the body to the brain.

The cell bodies of vagal sensory neurons reside in paired (left and right) nodose ganglia and extend projections connecting the heart, lungs, liver, stomach, pancreas, and intestines to the brainstem nucleus of the solitary tract (Berthoud and Neuhuber, 2000). Single-cell sequencing and physiological studies have revealed a diverse array of vagal cell types (Bai et al., 2019; Cheng et al., 2026; Kupari et al., 2019; Prescott and Liberles, 2022). Subsets of neurons that project to the heart and aortic arch provide rapid sensory input on blood pressure and oxygenation (Guyenet and Bayliss, 2015; Liu et al., 2026; Prescott and Liberles, 2022; Zeng et al., 2018). Others innervate the lungs, sensing stretch, airway obstruction, and chemical and pathogenic irritants (Almanzar et al., 2025; Nonomura et al., 2017; Schappe et al., 2024; Williams et al., 2016). Gastrointestinal-projecting neurons detect mechanical stretch (more prevalent in the left nodose) or the presence of nutrients via direct synaptic connections and gut hormone receptors (more prevalent in the right nodose) (Bai et al., 2019; Cheng et al., 2026; Han et al., 2018; Li et al., 2022; Neuhuber and Berthoud, 2021; Tan et al., 2020; Williams et al., 2016). Cytokine-responsive neurons additionally convey inflammatory-related signals from multiple peripheral sites to the brain (Almanzar et al., 2025; Goehler et al., 1998; Huerta et al., 2025; Jin et al., 2024). Collectively, these neurons communicate detailed interoceptive sensory input about the internal state of the body needed to respond adaptively to allostatic disturbances and maintain homeostatic balance. The potential impact of ELA on the internal physiological state and the sensory neurons that convey this information remains incompletely understood.

Early environmental experiences can durably alter neural circuit structure and function, with consequences that persist long after the exposure has ended. In rodent models of ELA that generate unpredictable maternal care, these changes reflect disrupted developmental refinement, with immune and metabolic mechanisms frequently implicated. ELA impairs microglial pruning of excitatory synapses onto hypothalamic CRH neurons, resulting in a synaptic excess that contributes to aberrant adult stress responses (Bolton et al., 2022), and produces mitochondrial disruption and oxidative stress (Eagleson et al., 2020; Eagleson and Levitt, 2025; Panvini et al., 2026) (for review see (Birnie and Baram, 2025)). The functional consequences are broad, including impaired hippocampus-dependent memory and reduced hippocampal plasticity (Brunson et al., 2005; Rocha et al., 2021), anhedonia (Goodwill et al., 2019; Zheng et al., 2024), reduced social behavior (Bonapersona et al., 2019; Kohl et al., 2015) and altered corticolimbic connectivity (Guadagno et al., 2018; Johnson et al., 2018). These effects extend to the vagal system, in which ELA alters the timing of forebrain innervation of the dorsal vagal complex (Card et al., 2005), and enhances hypothalamic gastric autonomic circuits in juvenile rats (Banihashemi and Rinaman, 2010). Recent evidence of altered transcription and depressed vagal motor tone, measured through heart rate variability, further points to ELA-induced alterations occurring in autonomic circuits (Panvini et al., 2026; Rhoads et al., 2026). Whether ELA likewise alters vagal afferent neurons that provide interoceptive sensory input to these circuits has not been examined.

An effort to gain a greater understanding of ELA-vagal circuit relations is warranted, given the impact of developmental stress on the brain and body (Boyce et al., 2021). Here we investigate the principal visceral afferent pathway between peripheral and central structures: vagal sensory neurons. A late adolescent time point was selected for the present study, as it represents a period of emergence of physical and mental health issues due to early adversity exposure (Belsky et al., 2015; Breslau et al., 2014; Horn et al., 2019), and because little is known about the molecular state of nodose neurons during this period. We used bulk sequencing to identify side-specific (left vs right nodose ganglion) changes in gene expression that persist into late adolescence, when vagal afferents are functionally mature (McCoy et al., 2026). ELA reduced expression of several inflammation-associated transcripts downstream of interferon signaling, diminishing their normal pattern of lateralization. Additional molecular neuroanatomical analyses resolved these changes at single-neuron resolution. Consistent with this transcriptional signature, we observed a reduction in IBA1+ macrophages within the nodose ganglia of mice exposed to ELA. Together, the data are consistent with a reduction in neuroimmune markers within the nodose ganglion that persists long after the adverse exposure has ended.

## 2. Method

### 2.1 Animals

Eight-week-old female and male C57BL/6J mice were obtained from the Jackson Laboratory and bred in the Children’s Hospital Los Angeles (CHLA) vivarium. Mice were housed on a 13:11h light and dark cycle at 22℃ with ad libitum access to a standard chow diet (Picolab Rodent Diet 5053) and provided one cotton fiber nestlet square, weighing approximately 2.7g.

### 2.2 Early-Life Adversity Paradigm

A modification of the limited bedding and nesting (LBN) paradigm, developed by Rice, et al., was used to model ELA in mice through fragmented maternal care (Eagleson and Levitt, 2025; Rice et al., 2008). To reduce variation in early postnatal care due to maternal experience, all care as usual (CAU) and early-life adversity (ELA) litters were derived from the second litters produced by each dam. For breeding, 1-2 dams were housed with one male for 10 days and then removed. Following the birth of the second litter, on postnatal day 2 (P2), all litters were culled to six pups while preserving a ratio of sexes of 3:3 or 4:2. Litters were then allocated to the CAU or ELA condition by alternating, with one litter assigned to CAU for every two assigned to ELA. This unequal allocation was used because approximately 60% of ELA litters, but nearly all CAU litters, met the maternal-care inclusion criteria described below; the 1:2 ratio was chosen so that group sizes would be approximately equal after those criteria were applied. In the CAU condition, the dams and their pups were placed in a fresh cage containing 100 g of corn husk bedding, 2.7g of cotton nestlet, and an elevated hut. In the ELA condition, dams and their pups were placed in a fresh cage containing a wire platform separating the animals from 50 g of corn husk bedding. ELA cages contained half of a cotton nestlet (1.35g) and no elevated hut. This ELA cage environment produces fragmented and unpredictable maternal care, with an increase in the number of dam sorties (nest exits) that occur, particularly during the period from postnatal days 3 to 5 (P3-P5). This generates a stress response in the pups characterized by a modest reduction in body weight and elevated plasma corticosterone by P9 (Birnie and Baram, 2025; Rice et al., 2008; Walker et al., 2017).

To validate the ELA paradigm in our vivarium and ensure consistency of dam behavior in each condition, nest entry and exit observations were conducted visually during two 30-minute observation periods (at approximately 0900 and 1500h) through the sidewall of the cage between P3–P5. Dam nest exits were assessed following the criteria established by Heun-Johnson and Levitt (2016): a dam was considered to have exited the nest when both hind paws were positioned outside the nest area (Heun-Johnson and Levitt, 2016). Because fragmented, unpredictable maternal care is a necessary component of the ELA model, a threshold was established to ensure only pups experiencing adversity were included in the study. ELA cages in which dams had 8 or more exits during the observation period were considered to meet the criteria. Similarly, CAU cages in which dams had fewer than 5 nest exits were considered to meet the criteria for a control cage environment. This ensured that each litter within the ELA group did empirically experience a stressful early-life environment, and conversely, that each litter within the CAU group did not experience fragmented maternal care. Approximately 60% of ELA litters and nearly all CAU litters met these inclusion criteria. Litters that did not meet criteria were excluded before any downstream analysis and are reported in Figure 1C.

**Figure 1.**
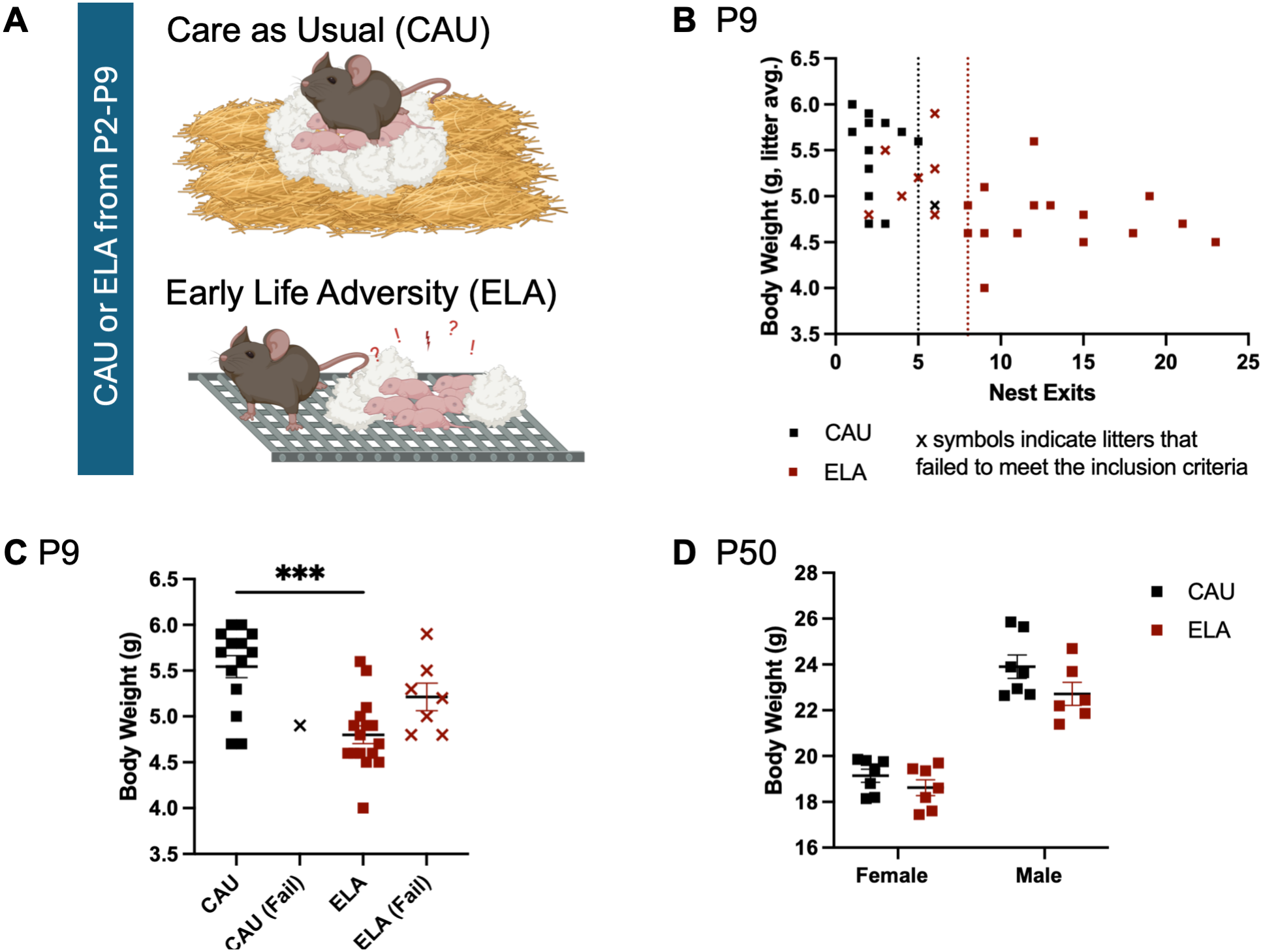
Characterization of CAU and LBN paradigm. A) Schematic of the CAU and ELA home cage environments provided from P2-9 using the limited bedding and nesting (LBN) model. The CAU group was provided the standard amount of bedding and nesting material. The wire grid inserted into the ELA cage bottom prevented access to bedding, with a half the standard amount of nesting material to trigger stress in the dam and pups. B) The sum total of nest exits counted during two 30-minute observational windows correlated with reduced body weight at P9. The black dotted line represents the cutoff of 5 nest exits or fewer for inclusion in the CAU group. The dark red dotted line represents the cutoff of 8 nest exits or more for inclusion in the ELA group. C) Average body weight (mean and SEM) of each litter on P9 in CAU and ELA groups that either met or failed the inclusion criteria based on the number of nest exits (n=14-16 for groups that met criteria). An ordinary one-way ANOVA was used to test for differences in body weight between groups. (*** p<0.001) D) No significant difference in the average body weight of sex-matched CAU and ELA mice on P50 (n=7 litters, each point represents the sex-matched average for each litter).

Because the CAU and ELA conditions require visibly different cage environments, investigators could not be blinded to condition during the exposure period. All tissue processing, image acquisition, cell counting and image analysis were performed blind to experimental group. Sample sizes were based on those used in previous studies applying this paradigm and on tissue availability; no a priori power calculation was performed.

### 2.3 Bulk-RNA sequencing

Nodose ganglia were dissected from mice on P50 from CAU and ELA mice of both sexes. Nodose ganglia were pooled from two mice of the same sex, side and rearing condition within each litter, yielding one sample per litter per side per sex. Each sample therefore represents an independent biological replicate; no technical replicates were sequenced. Tissue was snap-frozen in a microfuge tube on powdered dry ice and stored at −80°C until further processing. Total RNA was isolated using the RNeasy micro kit (catalog #74004, QIAGEN) as specified by the manufacturer. Quality control testing, library preparation, and sequence data were generated by the Spatial Biology and Genomics Core of Children’s Hospital Los Angeles. Briefly, total RNA quality was determined by measuring RNA Integrity number (RIN) using an Agilent Bioanalyzer RNA Pico chip. Transcriptome libraries were prepared using 50 nanograms of RNA and processed with NEB Next Ultra II Directional RNA Library Prep Kit using single indexing following the manufacturer’s protocol. Library quality was determined using the Agilent Bioanalyzer DNA 1000 chip. Libraries were sequenced using paired-end (150 bp x 150 bp) chemistry on the Illumina NovaSeq X platform.

Samples were sequenced to a mean depth of 28.1M reads per sample, enabling detection of low abundance transcripts that are sometimes missed by single-cell approaches. Samples had a mean overall alignment rate of 97.8% (range 89.2–98.7%), 1.6% ribosomal reads (range 0.8–4.6%), and a mean of 13,674 genes detected per sample at CPM > 1 (range 13,503–13,975).

Sample outliers were identified by principal component analysis of normalized expression prior to differential expression analysis. Two samples were clearly visually separated and were excluded, leaving 62 samples (CAU: 16 left, 16 right; ELA: 15 left, 15 right). Both excluded samples were independently flagged by alignment quality metrics (one had the lowest overall alignment rate in the dataset, 89.2%; the other showed an atypical coding/UTR read distribution). No further samples were removed at any stage.

Reads were mapped to the UCSC mm10 transcript set using Bowtie2, and gene counts were estimated using RSEM. The TMM method in the edgeR R package was used for gene count normalization. Differentially expressed genes (DEGs) were identified using edgeR. Gene-set testing was performed in edgeR/limma. Self-contained, directional testing used ROAST (via fry); competitive testing used CAMERA with the inter-gene correlation estimated from the data rather than the default fixed value. The gene set was specified in advance from the primary differential expression analysis. Differential expression analysis was performed by the Spatial Biology and Genomics Core of CHLA. Gene-set and interaction analyses were performed subsequently using edgeR [5.0.0] and limma [4.0.0] under R [4.6.2].

### 2.4 Immunohistochemistry

At P50, mice were anesthetized with ketamine/xylazine and underwent transcardiac perfusion in a fixative solution of 4% paraformaldehyde (PFA) in 0.1 M PBS, pH 7.4, and cryoprotected overnight in 20% sucrose solution. The tissue was embedded in OCT (Tissue-Tek Optimal Cutting Temperature Compound) and frozen on dry ice. Tissue sections of 20 *μ*m thickness were mounted on SuperFrost microslides (VWR) in series of five. The slides were stored at −20℃ until further processing. To stain and count the number of IBA1+ cells in nodose ganglia tissue, the slides were incubated in blocking solution (3% Triton, 5% normal donkey serum in PBS) for one hour, then overnight in primary anti-IBA1 antibody (1:1000; WAKO cat 019-19741) diluted in the blocking solution. The second day consisted of PBS washes and incubation for 30 minutes with the secondary Alexa anti-rabbit 594 antibody (1:500; Jackson ImmunoResearch catalog #711–586-152; RRID:AB_2340622). Following incubation with DAPI (1:10,000 in PBS) solution for five minutes, multiple washes of PBS were performed. Prolong Gold antifade solution and a coverslip were applied, and slides were left to dry overnight.

### 2.5 Dual HiPlex RNAscope and immunochemistry (IHC)

ACD’s dual in situ hybridization and IHC technology was used to localize transcripts to specific cell types on nodose ganglia tissue sections. Using separate cohorts of CAU and ELA mice from the bulk sequencing experiments, dissected tissue was perfused with 4% buffered PFA solution, cryoprotected, and frozen at −80°C. For all animals, the left and right nodose tissue samples were processed separately, according to the RNAscope HiPlex version 2 kit. Sections of 20 µm thickness were collected and mounted on SuperFrost Plus slides. Following tissue sectioning, slides were baked at 60°C for 30 minutes, then post-fixed in 4% PFA for 15 mins. Sections were dehydrated in a series of graded ethanol concentrations (50-100%) and air-dried. Target retrieval was performed at 99°C for 15 minutes, then tissue was protease-treated for 30 mins. Probes were hybridized for 2 hours at 40°C, followed by a three-step amplification with washes. Multiplexed probes included 12 genes (*T1-Stat1, T2-Cartpt, T3-B2m, T4-Gbp3, T5-Faim, T6-C4b, T7-Cx3cr1, T8-Mpz, T9-Emcn, T10-Trpa1, T11-Fabp7, and T12-Ifit3*). Fluorophore labeling and imaging occurred in four rounds (T1-T3, T4-T6, T7-T9, T10-T12). A subset of labels (*Cx3cr1*, *Mpz*, *Emcn*, and *Fabp7*) were initially chosen to identify transcripts in non-neuronal cell types, however, because most transcripts localized to the cytoplasm and not the nuclear compartment and antibody labeling of somatic borders in these cell types was incompatible with HiPlex processing, expression in these cell types was not evaluated. Between each round fluorophores were cleaved, the next set of probes was labeled, followed by washes, DAPI staining, application of mounting media and coverslip, and confocal imaging. DAPI counterstaining in each round of labeling and imaging was used to anchor alignment of the confocal images across all rounds.

To label the neuronal cell bodies in nodose ganglion sections, we used immunochemistry with primary mouse anti-HuC/D antibody (1:500, catalog #A-21271, Thermo Fisher Scientific; RID:AB_221448) in accordance with published protocols (Ghoddousi et al., 2022). The slides were blocked for 30 minutes with 10% normal donkey serum and incubated with primary antibody incubation solution (in 1xPBS + 1% BSA) overnight. Following PBST washes, slides were incubated in secondary antibody solution (Donkey Anti-Mouse Alexa 594, Jackson ImmunoResearch catalog # 715–586-151, RRID:AB_2340858,1:500 in stock solution) for 1 hour at room temperature. Following PBST washes, sections were counterstained in DAPI solution, washed, and mounted in Prolong Gold. Slides were stored at 4°C degrees until imaged for HuC/D and DAPI.

### 2.6 Image acquisition

For immunostained and HiPlex labelled slides, imaging and analyses were performed blinded to the experimental group and side. Sections were imaged on a Stellaris next-generation White Light Laser (WLL) confocal microscope to acquire 40x water-corrected, magnified, z-stacked images, with z-stack step size determined by optimal system settings collected in 14 steps. The imaging parameters were 1024 × 1024 resolution. For macrophage cell counts, two sections containing the center of the ganglia were selected from each animal for imaging and analysis, and macrophage counts from each section were averaged. Maximum intensity projections of each z-stack were used to manually count the number of IBA1+ cells colocalized with DAPI using the FIJI plugin cell counter. Total IBA1+ cell counts per sample were normalized to the total area quantified in each nodose ganglion section. Analysis of HiPlex-labelled images is described in the following section.

### 2.7 Single-cell automated multi-plex pipeline for RNA quantification and spatial mapping

Image processing and data analysis workflow was performed using the SCAMPR pipeline, as described previously (Ghoddousi et al. 2022). The processing requires four rounds of confocal imaging, followed by image registration to generate an overlay of the probe labeling. From each round of confocal imaging, z-stacks from each labelled probe were flattened into maximum intensity projections using FIJI software, then registered using ACD RNAscope HiPlex Image Registration software using DAPI as the common anchor across all imaging rounds. Neuronal cell soma boundaries from the HuC/D images were identified to generate single neuron regions of interest (ROIs), using either FIJI or Cellpose (Stringer et al., 2021). Thresholding of images was performed manually and the signal was converted to a binary positive or negative value. Area fraction was measured in each single-neuron ROI using a FIJI macro for each of the 12 probes. The SCAMPR pipeline (GitHub), with R code modifications, was used to tailor the pipeline to the current study. Data analysis included quantification of gene expression, mean, sum, and cellular co-expression under R [4.6.2].

### 2.8 Statistical analysis

The data were statistically analyzed using R. For bulk sequencing experiments, each graphed point represents males or females from independent litters of either CAU or ELA conditions. For all other experiments, each graphed point represents a single animal from independent CAU or ELA litters. For analysis of the mean and summed gene expression, Welch’s two-sample t-test was used, with Benjamini-Hochberg FDR adjustment to correct for multiple comparisons. A Wilcoxon rank-sum test was used for percent-positive cell expression and a Mann-Whitney U test for analysis of gene co-expression in *Trpa1*+ neurons. Both tests included FDR adjustment to correct for multiple comparisons. GraphPad Prism (RRID: SCR_002798) was used to generate figures for publication.

## 3. Results

To assess the impact of ELA on vagal sensory ganglia, we used the limited bedding and nesting paradigm (LBN; **Figure 1A**) to produce a stressful environment for the dam and her pups from P2 to P9. As previously reported, reduced bedding and nesting material induces fragmented, unpredictable care by the dam, and a consistent reduction in pup weight by the end of the ELA period (**Figure 1B**) (Eagleson and Levitt, 2025; Heun-Johnson and Levitt, 2016; Rice et al., 2008). Despite the consistent application of the limited bedding and nesting paradigm, some dams did not respond behaviorally by exiting the nest more frequently. Pups from these litters also exhibited higher body weights compared to pups from dams that made more frequent nest exits, suggesting that the mothers were not stressed and thus, were prospectively excluded from further analysis. To reduce the heterogeneity in the maternal care received by litters within each experimental group, and to validate that fragmented maternal care occurred, we adopted inclusion criteria of 8 or more nest exits for ELA litters and 5 or fewer nest exits for CAU litters. This produced highly consistent conditions for subsequent analyses. Among litters meeting these criteria, body weight differed significantly between CAU and ELA groups at P9 (**Figure 1C**). In the LBN paradigm, pups from CAU and ELA litters do not differ in weight by the time of weaning (Heun-Johnson and Levitt, 2016). Here, body weights were also equivalent at the time of tissue harvesting (P50; **Figure 1D**).

### 3.1 Gene expression in CAU nodose ganglia is lateralized

To examine the enduring impact of ELA on vagal sensory neuron gene expression, we performed bulk sequencing on nodose ganglion samples collected at P50. Based on previous reports of lateralized functional populations and gene expression (Cheng et al., 2026; Han et al., 2018), we analyzed gene expression separately in the left and right nodose ganglia. We first examined CAU mice to establish normal adolescent patterns and found significant lateralization between the left and right ganglia (**Figure 2**). 529 genes showed lateralized differential expression, at a false discovery rate (FDR) q < 0.05 and |fold change| > 1.2. *St3gal5*, *Gabra1*, *Calca*, *Ntrk1*, and *Gfra1* exhibited among the most robust increases in transcript expression in the left nodose ganglion. By contrast, transcripts highly enriched in the right nodose ganglion included *Nnat*, *Edn3*, *Cckar*, *Glp1r*, *Trpa1*, and *Th*. A comprehensive list of gene expression is provided in Supplementary Data File 1. The discovery of this lateralization established the analytical design, comparing gene expression changes between CAU and ELA within the same side.

**Figure 2.**
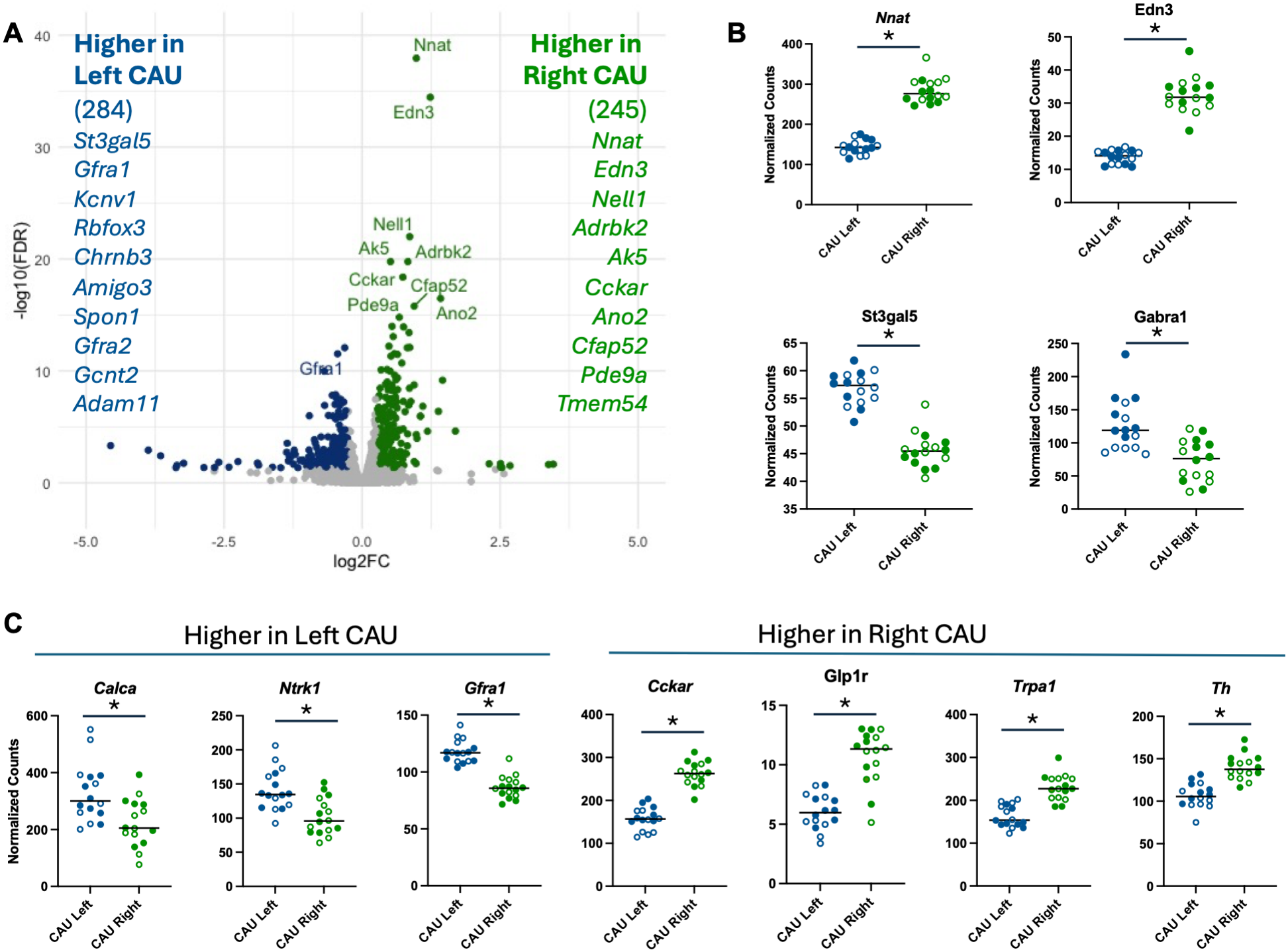
Differential expression of genes in the left and right nodose ganglia demonstrates lateralization in CAU mice. A) Volcano plot depicting differentially expressed genes (DEGs) in the left and right nodose ganglia of CAU mice (male and female). The top 10 DEGs highest in the left (blue) or right (green) nodose ganglia are listed, ranked by lowest FDR. (n= 7-8 per sex, or 16 per side). B) Normalized counts in the left and right nodose ganglia for the top 2 DEGs ranked by lowest FDR (*Nnat, Edn3, St3gal5, Gabra*). C) Cell-type markers differently expressed between the left and right nodose ganglia. In (B) and (C), open circles depict samples from females; closed circles depict samples from males. Line indicates median for each group. * FDR < 0.05.

### 3.2 ELA diminishes lateralized differences in immune regulatory genes

For side-specific CAU-ELA comparisons, no transcripts met the FDR < 0.05 threshold. Transcripts showing altered expression with p < 0.05 and more than 1.2 fold changes were retained only if they replicated in independently analyzed cohorts of males and females. Differential expression analysis comparing CAU and ELA mice identified multiple transcripts involved in immune signaling, including *Stat1* (a transcription factor downstream of type I and type II interferon signaling), *B2m* (the light chain of MHC class I molecules), *Gbp3* (an interferon-stimulated GTPase), *Ifit3* (an antiviral effector induced by interferon), *C4b* (a component of the classical complement pathway), and *Faim* (a Fas apoptotic inhibitory molecule that protects against apoptosis and oxidative stress) (**Figure 3**). Notably, expression of *Stat1*, *B2m*, *Gbp3*, and *C4b* was greater in the left ganglia of CAU mice compared with the right. This lateralization was absent in nodose ganglia from ELA mice, owing to reduced expression on the left side. Nuclear-encoded mitochondrial and OXPHOS gene sets did not differ significantly between conditions.

**Figure 3.**
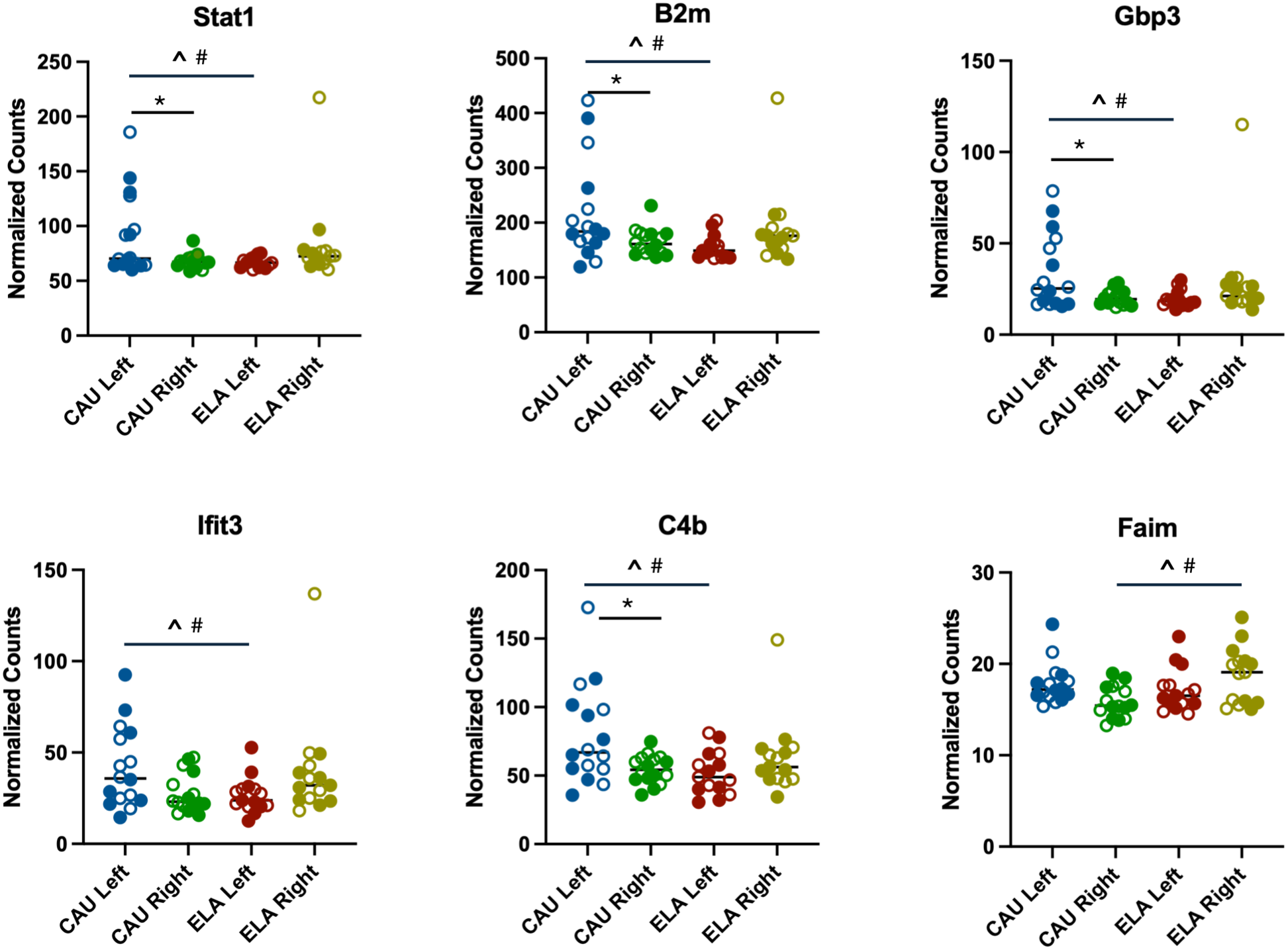
ELA disrupts the lateralized expression of immune-regulatory genes observed in CAU nodose ganglia. Normalized counts from bulk-sequencing comparing six immune-related genes (*Stat1, B2m, Gbp3, Ifit3, C4b, Faim*). Statistical analysis for males and females was completed separately but graphed together. Open circles depict samples from females; closed circles depict samples from males (n=7-8 per sex, or 16 per rearing condition). Significance is indicated using the following symbols: * p<0.05 comparing CAU left and right, ^ p<0.05 comparing male CAU and ELA, # p<0.05 comparing female CAU and ELA.

No individual transcript survived genome-wide correction for the interaction between side and rearing condition. The interferon-related transcripts identified in the primary analysis (*Stat1*, *B2m*, *Gbp3*, *Ifit3*, *C4b*) were strongly co-expressed across samples (mean inter-gene correlation 0.72), so we analysed them together as a single module rather than as independent genes. Two complementary tests were applied: the first asked whether the module as a whole showed a different left–right pattern in ELA than in CAU, and the second asked whether it did so more than genes elsewhere in the transcriptome. Both were significant (p = 0.0015 and p = 1.2 × 10^-4^ respectively), indicating a selective loss of immune-gene lateralization following ELA.

To map the spatial distribution of immune-responsive genes identified by bulk sequencing of nodose ganglia tissue, we performed highly multiplexed *in situ* hybridization (Hi-Plex RNAscope). Expression was quantified in four ways: 1) summed gene expression (i.e. total expression across all neurons in each sample; **Figure 4**); 2) the proportion of neurons expressing each gene (**Figure 5**); 3) mean gene expression per neuron (**Figure 5**); and 4) co-expression of each gene within neurons expressing a marker gene of interest (e.g. *Trpa1*; **Figure 6**).

**Figure 4.**
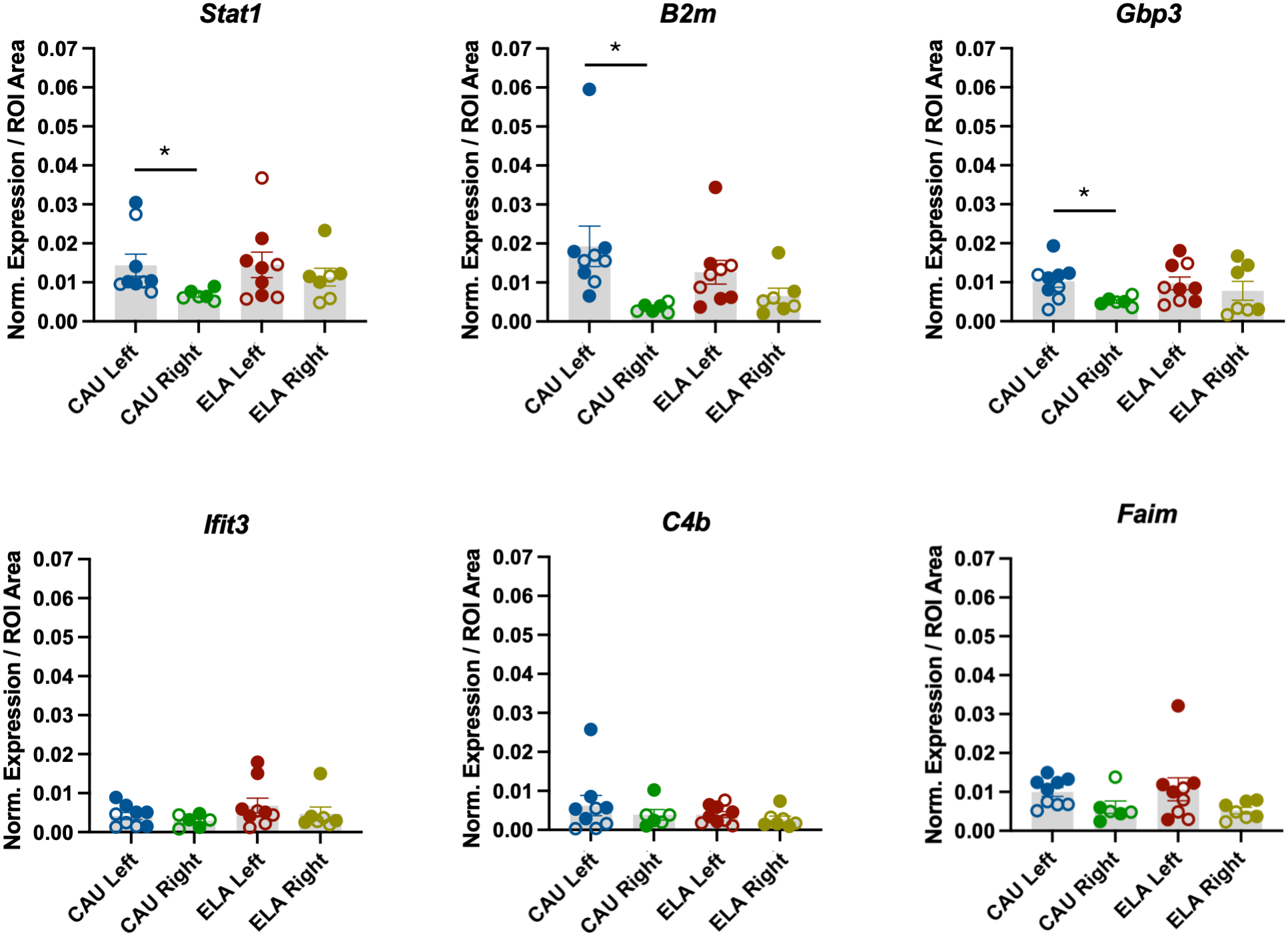
HiPlex RNAscope and SCAMPR analysis of lateralized gene expression. Analysis reveals a loss of lateralized expression of immune-responsive genes following ELA in the left and right nodose ganglia. Normalized gene expression over the sum total of neuronal ROIs of immune related genes (*Stat1, B2m, Gbp3, Ifit3, C4b* and *Faim*) calculated using Welch’s two-sample test and FDR adjustment (n=6-9 per condition or 13-18 per side) group of p <0.05 significance.

**Figure 5.**
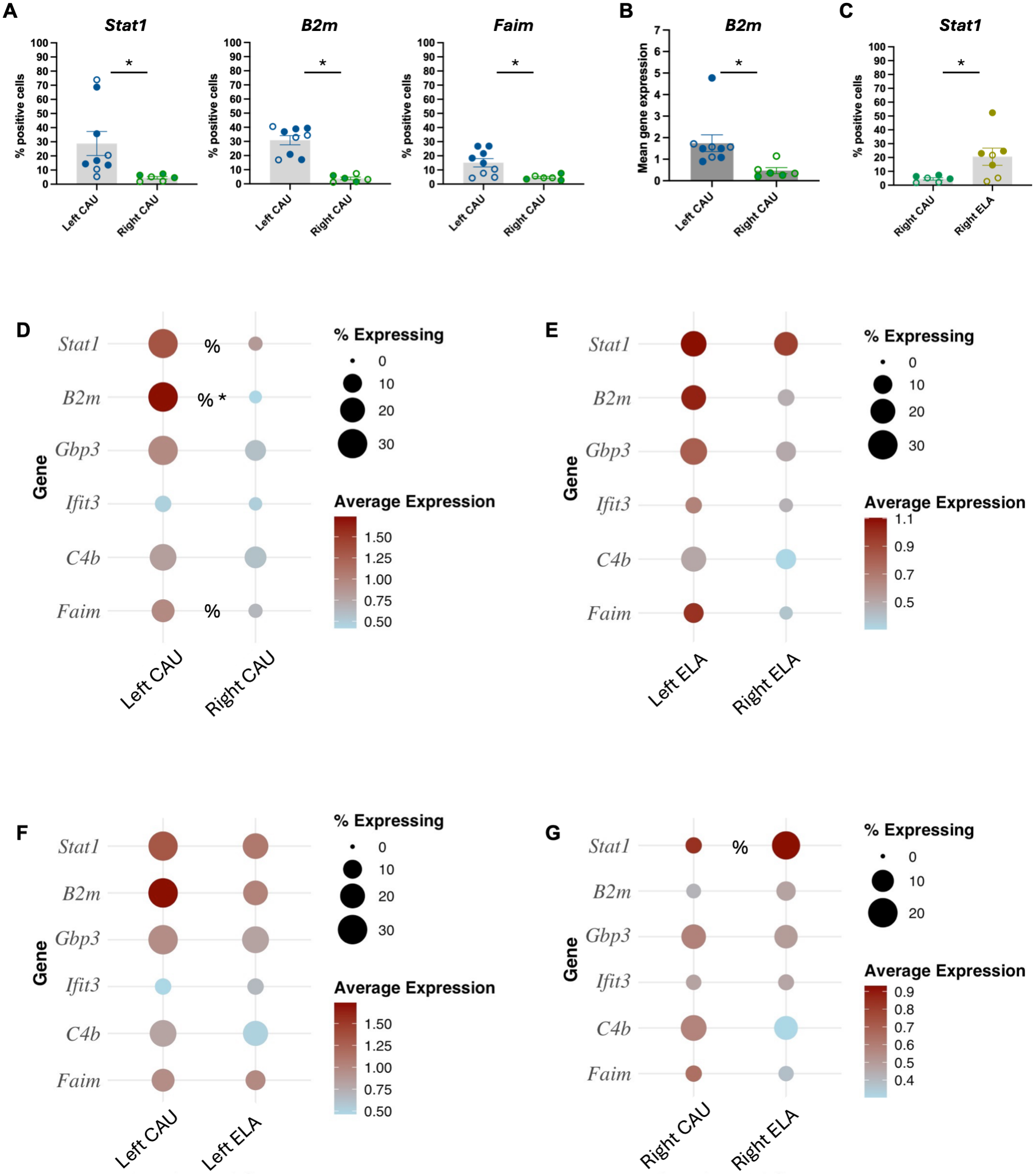
The proportion of neurons expressing *Stat1* in the right nodose ganglion increases following ELA. Dot plots illustrate differences in the percentage of cells expressing each gene and average gene expression of all neurons between the groups. A-B) Plots compare gene expression in the left versus right nodose ganglia from CAU (A) and ELA (B) mice. C-D) Plots compare gene expression from CAU to ELA mice in ganglia collected from matched sides. The % symbol indicates a significant difference in the percent of cells expressing a gene (p < 0.05). * sign indicates a significant difference in average gene expression per cell (p < 0.05).

**Figure 6.**
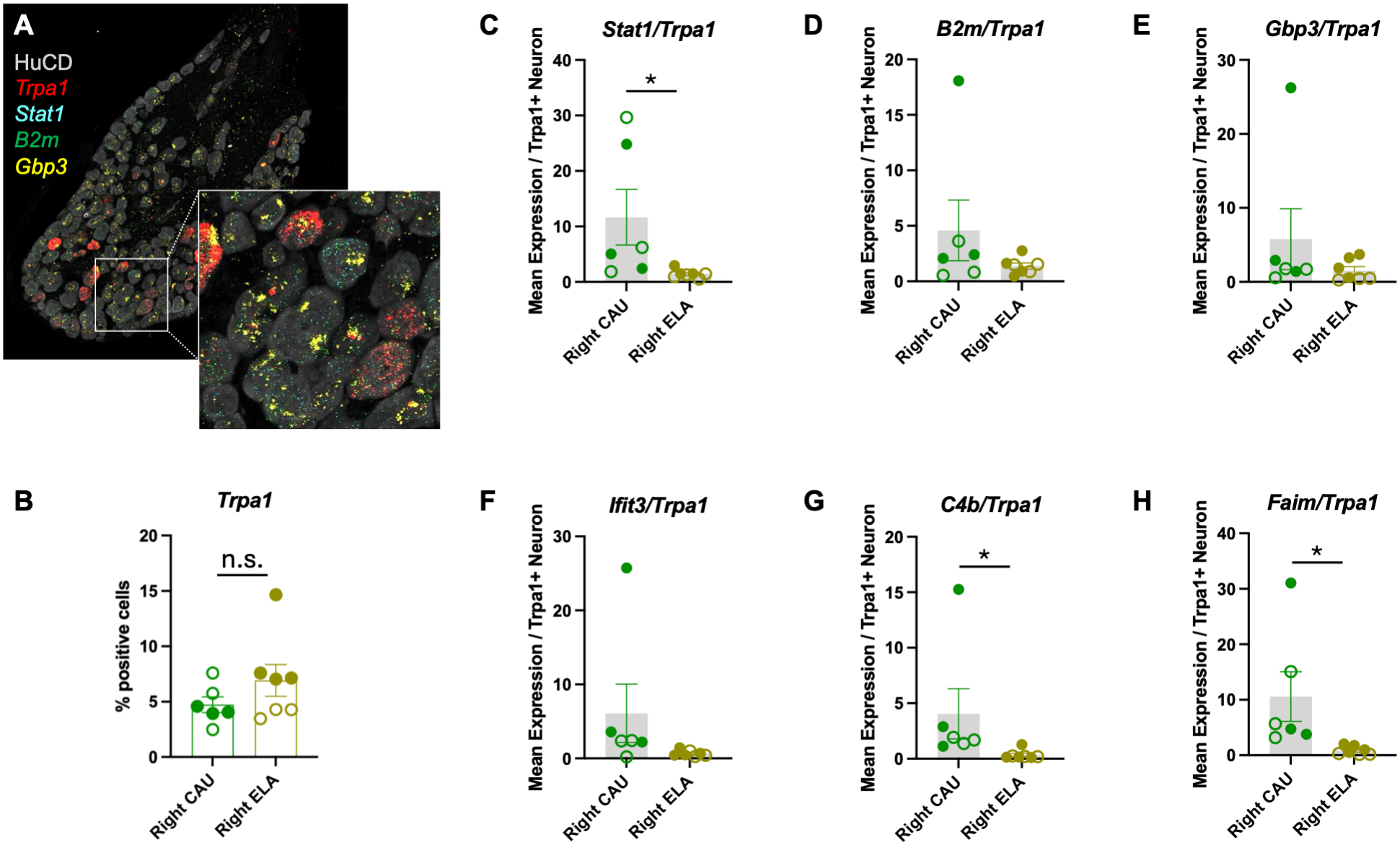
Expression of immune-responsive genes is reduced in Trpa1+ neurons in the right nodose ganglion following ELA. A) Representative Hi-plex image of nodose ganglion neurons labeled for HuCD (grey), *Stat1* (cyan), *B2m* (green), *Gbp3* (yellow), and *Trpa1* (red). B) The percentage of positive *Trpa1* neurons does not significantly differ in right CAU and ELA samples. C-H) Mean expression of each gene within the Trpa1+ subset of neurons. * Indicates a significant difference in average coexpression per cell significantly different p < 0.05 following correction for multiple comparisons (FDR adjustment) (n=6-7 per condition).

The molecular anatomical analysis was in general agreement with the bulk sequencing results. Summed gene expression in the CAU nodose exhibited lateralized differences in the expression of *Stat1*, *B2m*, and *Gbp3,* whereas no lateralization was observed for *Ifit3*, *C4b*, or *Faim* (**Figure 4**). Notably, the nodose ganglia in mice exposed to ELA showed no lateralized expression of *Stat1*, *B2m*, or *Gbp3*, consistent with attenuation by ELA of side-specific differences in these immune regulatory genes.

### 3.3 ELA alters immune gene expression at single-neuron resolution

We next asked whether differences in gene expression resulting from ELA occurred within neuronal populations (labelled by HuCD), and whether differences occurred through modulation of the percentage of neurons expressing these genes or by changes in expression level within those neurons. In the CAU samples, the percentage of neurons expressing *Stat1, B2m,* and *Faim* was higher in the left compared to the right nodose ganglion, suggesting that the proportion of cells expressing these markers underlies the lateralized differences (**Figure 5A and D**). Mean expression per neuron of *B2m* was also lower in the right nodose ganglion of CAU mice, contributing further to lateralized expression of this gene (**Figure 5B and E**). The degree of lateralized expression was reduced in nodose ganglion samples collected from ELA mice (**Figure 5F and G**). To determine whether reduced lateralization arose from changes in the left or right nodose ganglion, side-specific analyses were completed (**Figure 5F and G**). This revealed a significant increase in the proportion of *Stat1*-expressing neurons in the right nodose ganglion of ELA mice (**Figure 5C and G**). Considered together, the *in situ* hybridization data suggest that more neurons in the ganglion, each expressing less *Stat1,* underlie the differences observed from bulk sequencing.

### 3.4 ELA downregulates immune-related genes in Trpa1+ neurons

Recent work has demonstrated the importance of *Trpa1*+ neurons in the nodose ganglion for relaying immune-related signals from the periphery to the brain (Jin et al., 2024). Given that many of the genes differentially expressed between CAU and ELA mice were related to inflammatory signaling, we determined whether *Trpa1*+ neurons had altered co-expression of the immune-responsive genes identified by bulk sequencing (**Figure 6**). The overall proportion of *Trpa1*+ neurons did not differ between CAU and ELA conditions (**Figure 6B**); however, there was a trend toward an increased proportion of *Trpa1*+ neurons in male ELA mice. The *Trpa1*-expressing subset of neurons exhibited significantly diminished mean expression of *Stat1, C4b* and *Faim* in the right nodose ganglia of ELA mice. These results indicate that although ELA mice exhibited an increased proportion of *Stat1*+ neurons in the right nodose ganglion (Fig 5C), mean *Stat1* expression within the *Trpa1*+ neuronal subpopulation was reduced. These differences were not observed in the left nodose ganglion. The data are consistent with a reduction of immune-responsive gene expression in the *Trpa1*+ population of neurons in the right nodose ganglion of ELA mice.

### 3.5 IBA1+ macrophage density is lateralized and reduced by ELA

We next extended analysis to determine if there were other indicators of immune disruption due to ELA in the adolescent nodose ganglion. Much like microglia in the central nervous system, macrophages are the resident immune cells of peripheral neural ganglia and are important for regulation of the local immune environment. Studies have shown that ELA disrupts this immune environment, altering microglial morphology and transcriptional state in central structures (Hoeijmakers et al., 2017; Reemst et al., 2022). To determine whether macrophages are affected in the nodose ganglion, we examined macrophage marker expression in the bulk sequencing data and quantified macrophages by immunohistochemistry. IBA1 (allograft inflammatory factor 1, *Aif1*) and *Cx3cr1* (C-X3-C motif chemokine receptor 1) are macrophage markers detected in the bulk sequencing samples (**Figure 7A and B**). *Cx3cr1* and *Aif1* exhibited a lateralized trend toward differential expression that did not reach statistical significance, but neither differed between side-matched CAU and ELA samples. Consistent with this, immunohistochemistry revealed significant differences in IBA1+ cell density between the left and right ganglia in CAU mice (**Figure 7C and D**). Despite the absence of a difference in *Aif1* transcript, immunostaining for IBA1+ macrophages revealed a significant reduction in the left nodose ganglion of ELA mice compared to CAU controls, indicating that bulk transcript measures lack the sensitivity to detect changes confined to a minority cell population. Together, the data suggest that ELA produces lasting alterations in the neuro-immune environment of the nodose ganglion.

**Figure 7.**
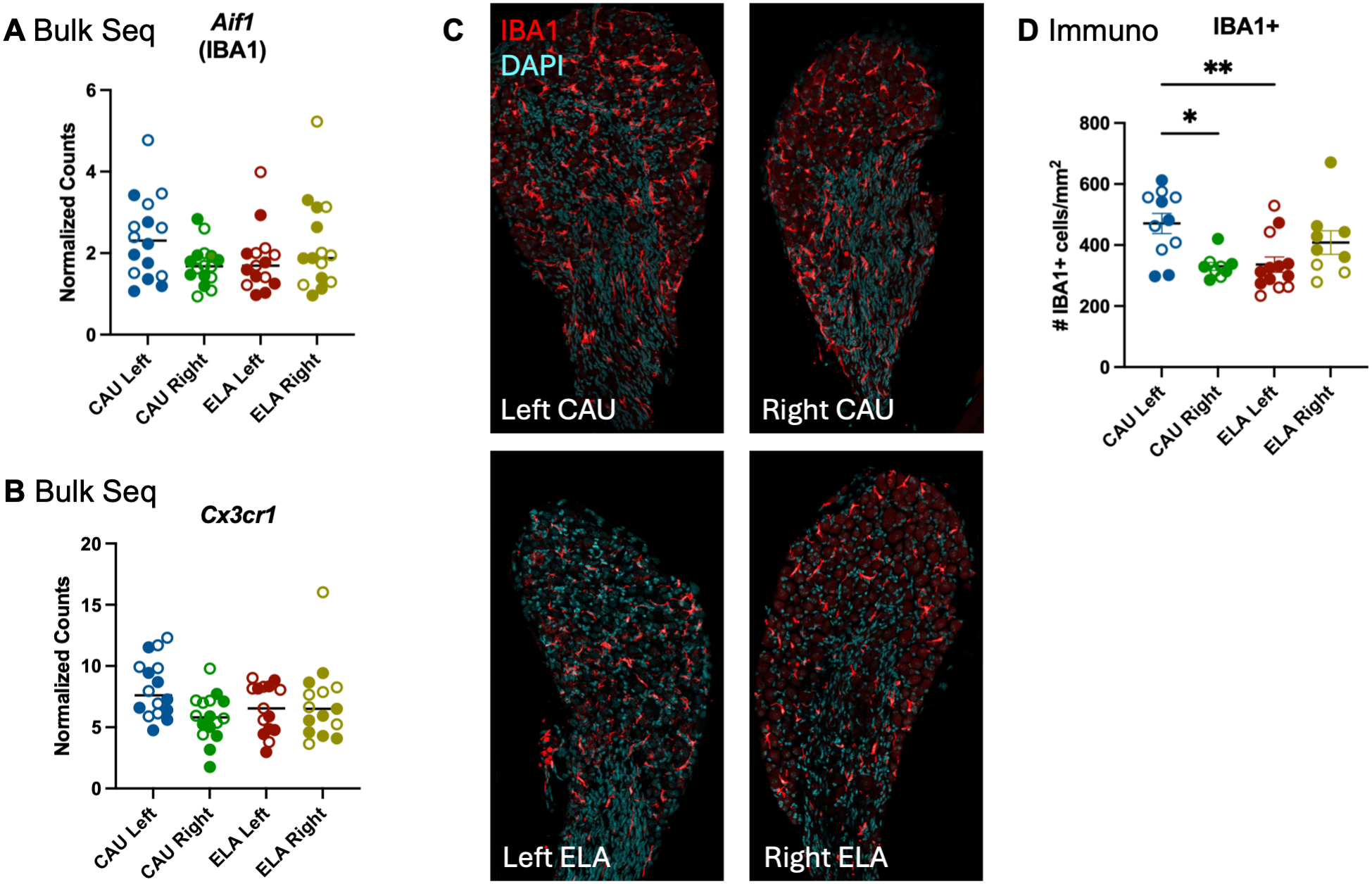
Lateralization of macrophage number identified in CAU mice is abrogated following ELA. A-B) Normalized counts for macrophage-associated genes, *Aif1* (gene translated into IBA1 protein) and *Cx3Cr1,* measured by bulk sequencing completed in the left and right nodose ganglia C) Representative immunostained images of IBA1+ macrophages (red) with DAPI+ nuclei (cyan) demonstrate clear differences between the left and right nodose ganglia in CAU mice that are lost due to reductions in the number of macrophages in the left nodose ganglion in ELA mice. D) Quantification of the number of macrophages per mm^2^ in immunostained left and right nodose ganglia (n=9-13 per condition and 3-8 per sex).

## 4. Discussion

Disrupted interoceptive sensitivity has been identified in individuals who have experienced significant early life adversity or childhood trauma and is a feature of many mental health conditions (Khalsa et al., 2018; Schmitz et al., 2023). However, the molecular changes in interoceptive neurons following ELA have not been examined. Here we used the LBN paradigm to examine how ELA alters vagal interoceptive neurons in adolescent mice, a time period selected in this model to align temporally with reports of human studies describing the emergence of physical and mental health disturbances. First, the transcriptomic data from CAU mice demonstrate differential gene expression between the left and right nodose ganglia, as shown at older ages by others (Cheng et al., 2026). Interestingly, this lateralization was diminished following ELA in many genes related to inflammatory signaling. Mapping these expression patterns at the cellular level revealed that the proportion of *Stat1+* neurons was significantly increased in the right nodose ganglia of ELA mice. As Trpa1+ vagal sensory neurons have been demonstrated to coordinate immune responses, we examined how expression of inflammatory signaling-related genes was altered in this subpopulation (Jin et al., 2024). While the overall proportion of neurons expressing *Stat1* was increased in the whole ganglion following ELA, surprisingly, the mean expression per neuron in *Trpa1+* neurons was decreased. Similarly, *C4b* and *Faim* were also downregulated within *Trpa1^+^* neurons of the ELA group. The data suggest a dampening of inflammation-induced transcription during adolescence, though this will need to be demonstrated in future studies. Finally, analysis of the IBA1^+^ population in the nodose ganglia revealed a reduction in tissue macrophages in the left nodose ganglion following ELA, further indicating reduced inflammation-induced signaling capacity. Together, the results point to blunted vagal communication of inflammatory signals following ELA that persists long after the stress period.

### 4.1 Lateralized enrichment of immune-responsive transcription and macrophages in the left nodose ganglion of CAU mice

Using bulk sequencing, we identified several genes differentially expressed between the left and right P50 CAU nodose ganglia, a subset of which we confirmed by *in situ* hybridization. Lateralized gene expression has been reported previously, with genes associated with gut mechanosensation enriched in the left nodose ganglion, while genes related to gut nutrient sensation enriched in the right nodose ganglion (Cheng et al., 2026; Han et al., 2018). Consistent with these reports, our bulk sequencing demonstrates an enrichment of *Calca*, a marker of mechanosenstive stomach-projecting neurons (Bai et al., 2019) in the left nodose ganglion. Conversely, CCK and GLP-1 receptor expression was higher in the right nodose ganglion, suggesting greater sensitivity to gut hormone release. *Trpa1* expression, which confers sensitivity to chemical stimuli, was also enriched in the right nodose ganglion.

Here we extend these findings in CAU mice to highlight the lateralized expression of several immune-responsive genes within neurons (*Stat1*, *B2m*, and *Gbp3*), and to a greater enrichment of macrophages in the left nodose ganglion compared to the right. The functional consequences of this lateralized organization, particularly in the case of immune surveillance, remain to be determined. However, the viscera are not symmetrically arranged, and the sensory representation of these organs may therefore be positioned to match a lateralized sensory milieu. In the case of immune surveillance, the spleen is located on the left side of the body, and while speculative, left vagal afferents may therefore be better positioned to respond to cytokines and other immune-related signals originating locally from this organ. Vagal sensory neurons transmit information about immune state to the central nervous system, where it is used to coordinate sickness behaviors and responses to pathogens (Almanzar et al., 2025; Huerta et al., 2025; Jin et al., 2024; Silverman et al., 2023). Lipopolysaccharide (LPS)-induced activation of *Trpa1+* vagal neurons suppresses release of pro-inflammatory cytokines (IL-6 and IL-1β) and promotes release of the anti-inflammatory cytokine, IL-10 (Jin et al., 2024). Lateralized enrichment of macrophages and immune-responsive genes in the left nodose ganglion may therefore reflect this organization.

### 4.2 Asymmetric immune-responsive gene expression is diminished by ELA

While bulk sequencing identified genes with lateralized expression in CAU mice, several, including *Stat1, B2m, Gbp3, Ifit3, and C4b,* no longer exhibited this pattern in mice exposed to ELA. These genes all belong to the Stat1/interferon signaling pathway, and their reduced expression is consistent with the conserved transcriptional response to adversity (CTRA) (Cole, 2019; Cole et al., 2012). The CTRA has been described as a coordinated increase in pro-inflammatory transcription together with decreased transcription of interferon- and antibody-related genes expressed by leukocytes, and has been associated with social isolation, poverty, bereavement, chronic stress, and ELA (Cole, 2019; Leal et al., 2026). Here, ELA changed only the latter component, with gene decreases aligned with the CRTA. This pattern resembles molecular adaptations observed in other contexts of adversity that have been linked to impaired antiviral responsiveness in leukocytes. Our data extend this pattern to a tissue-resident population in a sensory ganglion known to regulate systemic inflammatory responses.

Stat1 is a canonical signaling factor in the interferon pathway, activated following viral infection, and drives expression of downstream pro-inflammatory genes (Regis et al., 2008). During prolonged inflammation, however, Stat1 activation drives neuronal chromatin remodeling and repression of synaptic genes, leading to neural network dysfunction (Liberto and Merkler, 2026). In the current study, Stat1 expression was highly variable in CAU mice, possibly reflecting minor immune challenges encountered in a specific-pathogen-free, but non-sterile vivarium. By contrast, ELA mice showed little such variability (Stat1 CAU SD = 0.50 vs 0.10 in ELA; Levene’s test, p = 0.006), with consistently suppressed expression of interferon-related genes. While functional studies remain to be conducted, we hypothesize that this constrained dynamic range could reflect reduced sensitivity to an interferon response, well after the ELA period has concluded.

### 4.3 ELA eliminates asymmetric IBA1+ macrophage density in the vagal nodose ganglion

IBA1 is a marker for macrophages and is upregulated during inflammatory activation (Waise et al., 2015). Here, we find a higher density of immunolabeled IBA1+ macrophages in the left compared to the right nodose ganglion of CAU mice. Data from bulk sequencing showed a similar trend that did not reach statistical significance in expression of *Aif1* (the gene encoding the IBA1 protein) and *Cx3cr1* (another macrophage gene). Similar to the transcriptional findings discussed above, this asymmetric pattern of macrophage enrichment was lost following ELA.

Several epidemiological and longitudinal prospective studies in humans exposed to early life adversity or childhood trauma point to persistent shifts in inflammation and immune dysregulation (Baumeister et al., 2016; Danese et al., 2007; Elwenspoek et al., 2017). In one study, maltreated children exhibited graded increases in C-reactive protein 20 years later (Danese et al., 2007). The reductions in IBA1+ macrophage density and interferon-responsive gene expression identified in the present study may reflect a sensory blunting of the vagal pathway that communicates inflammatory signals from the periphery to the brain. Future work will be needed to determine how these specific transcriptional changes due to ELA may result in altered lifespan vagal sensory afferent activity and sickness behavior following immune challenge.

## Resource Availability

### Lead Contact

Requests for further information should be directed to the lead contact, Anna Kamitakahara.

### Materials Availability

The study did not generate new materials.

### Data and Code Availability

Raw and processed RNA-seq data generated in this study have been deposited in the Gene Expression Omnibus (GEO) under accession number GSE355978.

Any additional information required to reanalyze the data reported in this paper is available from the lead contact upon request.

## Acknowledgements

We thank Amanda Whipple for assistance with mouse colony management, the Cellular Imaging Core of The Saban Research Institute (TSRI) at Children’s Hospital Los Angeles (CHLA) for access to microscopy equipment, and the Spatial Biology and Genomics Core of TSRI at CHLA for performing bulk RNA sequencing and analysis. Funding Sources: Research reported in this publication was supported by the National Institute of Diabetes and Digestive and Kidney Disease of the National Institutes of Health under award number R01DK126085 (to P.L.).

## Declaration of Generative AI and AI-assisted Technologies in the Writing Process

During the preparation of this work, the authors used ChatGPT (OpenAI) and Claude (Anthropic) to improve the clarity and grammar of author-written text and to assist with wording, organization, and presentation. ChatGPT was also used to troubleshoot issues with author-written code and cross-validate statistical comparisons. After using these tools, the authors reviewed and edited the content as needed and take full responsibility for the content of the publication.

